# MapPloid: efficient ploidy inference from high-mappability genomic regions

**DOI:** 10.64898/2026.12.04.771336

**Authors:** Pengfei Jiao, Shuang Wang, Xiu Wu, Shiqi Wang, Yidong Mao, Leyi Xu, Quanjun Hu

**Affiliations:** Key Laboratory of Bio-Resource and Eco-Environment of Ministry of Education, Laboratory for Ex Situ Conservation and Resource Utilization of Mountain Plants, College of Life Sciences, Sichuan University, Chengdu 610065, Sichuan, China; Chengdu Botanical Garden, Chengdu 610083, Sichuan, China

**Keywords:** ploidy inference, high-mappability regions, plant resequencing, allele counts, beta-binomial mixture model

## Abstract

Repetitive sequences can distort allele counts and complicate ploidy inference from plant resequencing data. We developed MapPloid to infer ploidy by combining high-mappability region selection with a truncated beta-binomial mixture model. We evaluated MapPloid using 152 samples from four plant taxa. A controlled comparison of genomic regions showed that high-mappability regions improved the separation of allele-frequency distributions among ploidy levels, including after matching sequencing depth. In a separate software comparison, MapPloid correctly classified 145 samples (95.4%), exceeding the 80.3–86.8% accuracy of the four nQuire and nQuack workflows tested. After reference preparation, median runtime across taxa was 4.27–5.99 min per sample, with median peak memory use of 0.21–0.25 GiB, indicating modest per-sample computational requirements. MapPloid provides a simple two-command interface with built-in support for batch processing, facilitating ploidy screening from aligned resequencing data.

## 1 Introduction

Polyploidization has shaped plant evolution, domestication, and trait diversity [1,2]. Knowing a sample’s ploidy is also important for variant calling, heterozygosity estimation, and allele-dosage analysis [3,4]. Chromosome counting and flow cytometry provide established ways to assess ploidy, but both require suitable biological material and experimental facilities. Inferring ploidy from resequencing data offers a practical alternative when such material is unavailable or many samples need to be screened.

Sequence-based approaches provide two main strategies for ploidy inference: reference-free analysis of sequencing reads and reference-based analysis of aligned reads. Reference-free tools, including GenomeScope, Smudgeplot, and ploidyfrost, infer genomic characteristics from k-mer frequency distributions or patterns in de Bruijn graphs [5–7]. Reference-based tools such as nQuire and nQuack use allele frequencies or counts at variable sites to infer ploidy from reads aligned to a reference genome [8,9]. Under ideal conditions, biallelic sites exhibit different expected allele-frequency peaks among ploidy levels: diploids show a peak at 1/2, triploids at 1/3 and 2/3, and tetraploids at 1/4, 1/2, and 3/4. Comparing observed allele-frequency distributions with these expected patterns provides a basis for ploidy inference.

The accuracy of reference-based ploidy inference depends on reliable allele counts. However, repetitive sequences and paralogous regions in plant genomes can complicate the unique alignment of short reads [10,11]. Misaligned reads may distort the observed allelic composition, whereas filtering ambiguous alignments can reduce the number of informative reads available for analysis. In addition, In addition, finite-depth sampling noise and systematic allelic bias can further obscure the expected allele-frequency patterns [12]. These challenges highlight the importance of selecting genomic regions that provide reliable allele counts for ploidy inference.

Existing tools address these challenges through read and site filtering; nQuire accepts BED files to restrict the regions analysed [8], and nQuack provides alternative filtering and modelling options [9]. Reference-genome mappability measures the mapping uniqueness of genomic sequences of a specified length under a defined mismatch threshold [10,11,13]. Restricting analysis to high-mappability regions may help reduce ambiguous read alignments and improve the reliability of allele counts. However, whether selecting high-mappability regions improves ploidy inference, and whether such benefits are consistent across different plant genomes, remain to be determined.

MapPloid combines high-mappability region-selection strategy with a truncated beta-binomial mixture model. It begins with a relatively small set of high-mappability regions and progressively expands the analysed regions only when the evidence is insufficient for a ploidy call. We evaluated MapPloid in two complementary experiments using the 152 samples form four plant taxa. First, we compared high-mappability, low-mappability, and randomly selected regions to evaluate how region selection affects allele-frequency distributions and ploidy classification. Second, we benchmarked the complete MapPloid workflow against nQuire and nQuack. Additionally,the effects of k-mer length, effective depth, and the number of fitted sites were investigated.

## 2 Materials and Methods

### 2.1 MapPloid workflow and statistical model

MapPloid consists of two commands: `prepare`, which builds reusable reference resources, and `call`, which infers ploidy for each sample from a sorted and indexed BAM file (Fig. 1). The `prepare` command uses GenMap [13] to identify high-mappability regions, removes assembly gaps and specified exclusions, and retains continuous segments of at least 10 kb. It then selects nested sets of regions totalling approximately 20, 50, and 100 Mb, distributed across chromosomes and 5 Mb blocks. The call command initially uses the 20 Mb panel and proceeds to a larger panel only when the current panel does not produce a definitive ploidy assignment. Allele counts are obtained using SAMtools `mpileup` [14].

**Figure 1.**
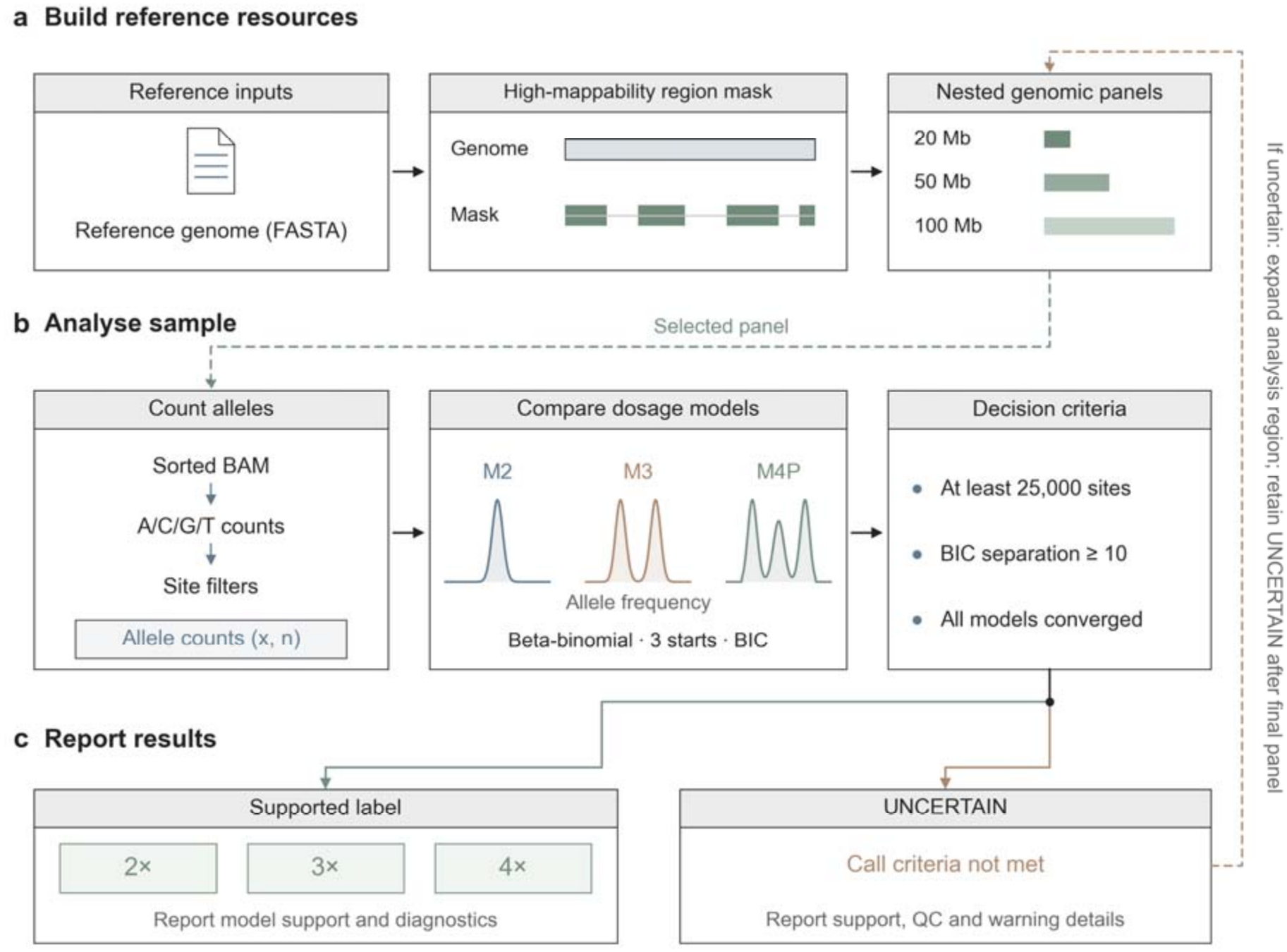
MapPloid workflow. a, The prepare command identifies high-mappability regions and constructs nested analysis panels. b, The call command extracts and filters allele counts, fits diploid (M2), triploid (M3), and tetraploid (M4P) models from three starting points, and compares them using BIC. A definitive call also requires enough eligible sites and convergence of all candidate models. c, MapPloid reports a ploidy label and diagnostics. If the calling criteria are not met, it expands the analysis to the next panel; results that remain unresolved at the largest panel are reported as UNCERTAIN.

For each candidate ploidy, MapPloid models one major allele’s read count relative to the combined read count of the two major alleles. The beta-binomial distribution accommodates overdispersion relative to the binomial model. Mixture components represent the expected allele dosages of diploids, triploids, and tetraploids. Each mixture component is truncated to allele frequencies of 0.15–0.85, and the likelihood is evaluated using the allele counts at these retained sites. MapPloid maximises this likelihood using L-BFGS-B algorithm from three predefined starting points and retains the converged solution with the highest likelihood. The multiple starts reduce dependence on a single initialization.

Candidate ploidy models are compared using the Bayesian information criterion (BIC) [15]. A definitive ploidy call requires at least 25,000 eligible sites, convergence of all three models, and a BIC difference of at least 10 between the second-best and best fitting models. The resulting ploidy is reported as 2x, 3x, or 4x. If these criteria remain unmet after the largest panel has been analysed, the result is reported as UNCERTAIN. By default, at most 100,000 sites are fitted. Additional diagnostics include block bootstrap results, chromosome-level consistency, and agreement with theoretical allele-frequency distributions. For

### 2.2 Samples, references, and sequencing depth

Both the region comparison and software benchmark used 152 samples: 42 banana accessions, 40 *Cochlearia* samples, 30 potato accessions, and 40 *Cyclocarya paliurus sensu lato* samples. These represented four plant families and comprised 76 diploids, 21 triploids, and 55 tetraploids (Table 1; Table S1). The correspongding sequencing data were obtained from the following BioProject accessions: banana data came from PRJNA1178355 [16] and *Cochlearia* data from PRJEB66308 [17]. Potato data came from PRJNA556263 [18], PRJNA766763 [19], and PRJNA933976 [20], and *Cyclocarya* from PRJNA356989 [21,22].

**Table 1.**
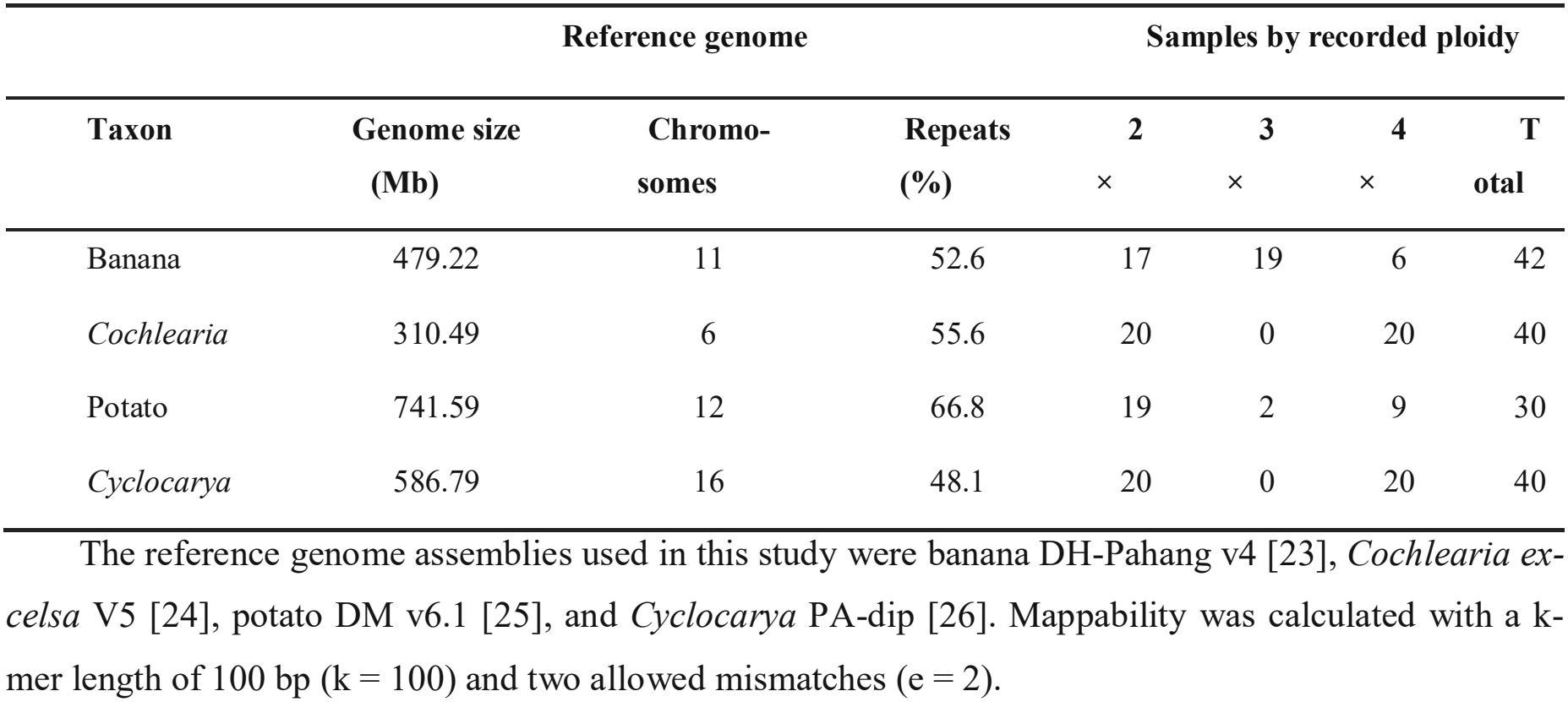
Reference genome characteristics and sample composition.

For samples with coverage above 25×, we used rasusa to target 20× coverage [27]. Reads were aligned to the corresponding reference, duplicates were marked, and effective depth was measured from the resulting BAM files.

### 2.3 Genomic distribution of selected regions

We characterized the complete set of high-mappability regions in each reference, retaining segments at least 10 kb. For each non-overlapping 1 Mb window along the chromosomes, we calculated the fraction covered by selected regions. We also calculated the selected fraction of each chromosome and of the nuclear genome.

We used GFF annotations to classify regions as exonic, intronic, or intergenic. To test whether high mappability regions were enriched within gene bodies, we compared their gene-body fraction with the genomic background using 1,000 randomisations. Randomised intervals retained their chromosome assignments, numbers, and lengths. Two-sided empirical P values were adjusted across the four references genomes using the Benjamini–Hochberg procedure [28]. We defined enrichment as the gene-body fraction in selected regions divided by that in the genomic background.

### 2.4 Comparing high-mappability, low-mappability, and random regions

To test the effect of region selection, we defined three genomic region classes based on GenMap mappability scores. HIGH regions comprised bases where all covering k-mers had a mappability score of 1, whereas LOW regions comprised bases where all covering k-mers had mappability scores ≤ 0.5. RANDOM regions were sampled from all valid nuclear genomic regions, representing analysis without mappability-based selection. HIGH segments were at least 10 kb long; LOW and RANDOM segments were at least 300 bp long. Reads were retained only if both mapping quality (MAPQ) and base quality of at least 20. Unmapped, secondary, supplementary, quality-control-failed, and duplicate-marked reads were excluded.

For each sample and region class, we randomly drew 50,000 eligible biallelic sites without replacement, or used all eligible sites when fewer were available (Table S2). Ten draws per class produced 4,560 model fits. Accuracy was first calculated within each sample as the fraction of draws matching its recorded ploidy, then averaged across samples within each taxon.

We also assessed whether minor-allele frequency distributions of recorded ploidy groups were more clearly separated in HIGH regions Minor-allele frequencies from 0.15 to 0.50 were divided into 35 bins. Distributions were normalised for each draw, averaged within samples, and square-root-transformed before principal component analysis (PCA). Within each taxon, one PCA was fitted jointly to HIGH, RANDOM, and LOW classes. Mean silhouette scores were calculated in the full frequency-distribution space using recorded ploidy to define groups [29]. To assess whether differences were explained by sequencing depth, we repeated the analysis after matching integer site depths among the three region classes within each sample.

Accuracy differences between HIGH and each of RANDOM and LOW were tested using two-sided exact paired sign-flip tests at the sample level. Holm correction was applied across the four taxa separately for each comparison [30]. We obtained 95% confidence intervals from 10,000 sample-level bootstrap replicates stratified by recorded ploidy.

### 2.5 Comparing software accuracy and resource use

In the software benchmark, we compared five complete calling workflows: MapPloid, and two configurations each of nQuire and nQuack. Running each workflow once on all 152 samples yielded 760 analyses. Here, *native* refers to running nQuire or nQuack workflow across the whole genome, whereas *prepare* refers to running the same workflow restricted to the high-mappability regions. MapPloid used its nested panels and expanded them as needed. Each tool retained its own count extraction, filtering, and model-fitting procedures.

For nQuack v1.0.4, we used the normal-mixture configuration illustrated in its official tutorial: type = fixed, with a uniform component. Filtering used min.depth = 10, max.depth.quantile.prob = 1, error = 0.01, and allele-frequency limits of 0.15–0.85. Counts were generated with a streaming preprocessing implementation before native nQuack processing and fitting; repeat-annotation filtering was not applied. nQuire was run using `create, denoise`, and `lrdmodel`.

Accuracy was the number of correctly classified samples divided by all 152 samples, including uncertain results. We report Wilson 95% confidence intervals and compared MapPloid with each competing workflow using two-sided exact McNemar tests, with Holm correction across the four comparisons.

Resource measurements covered processing from BAM input to result output. They included elapsed time, sampled peak process-group resident set size (RSS), peak disk use, and retained disk use. Tests used an Intel Xeon Gold 6130 processor and Ubuntu 22.04.2 LTS.

### 2.6 Effects of depth, k-mer length, and fitted site number

We used three potato accessions from PRJNA556263: diploid GON2, triploid CHA, and tetraploid ADG2 [18]. Their full-BAM effective nuclear depths were 53.22×, 44.10×, and 41.95×, respectively. Effective depth was the sum of quality-filtered nuclear coverage divided by total nuclear chromosome length. Each full BAM was subsampled to 5×, 10×, 15×, 20×, and 30×, with ten replicates at each depth. Including the three full-BAM baselines resulted in 153 analyses. For each candidate ploidy, ΔBIC was its BIC minus the lowest BIC among the candidates.

The k-mer length experiment used ten 20× BAM replicates per accession. We constructed high-mappability panels targeting approximately 100 Mb for k = 31, 50, 75, 100, 125, and 150, resulting in 180 analyses. All available regions were used when the target size could not be reached. Model support was measured as ΔlogL: the log-likelihood of the recorded-ploidy model minus the highest log-likelihood among competing models. Fitting was capped at 100,000 sites.

To isolate the effect of fitted site number, we used fixed filtered counts at 20× and k = 100. For each of the ten BAM replicates per accession, we fitted 25,000, 50,000, 100,000, 200,000, and 500,000 sites, with ten draws at each level, followed by one fit using all sites. Support was measured as the BIC of the best competing model minus that of the recorded-ploidy model.

## 3 Results

### 3.1 High-mappability regions vary widely across taxa and are enriched in gene bodies

We first examined how much of each reference genome passed high-mappability selection and where those regions occurred. The selected regions covered 43.66% of nuclear chromosome length in banana, 13.79% in *Cochlearia*, 17.09% in potato, and 25.32% in *Cyclocarya* (Fig. 2a). Their total lengths were 204.69, 32.71, 124.95, and 137.62 Mb, respectively (Table S3). Selected regions were more concentrated near chromosome ends.

**Figure 2.**
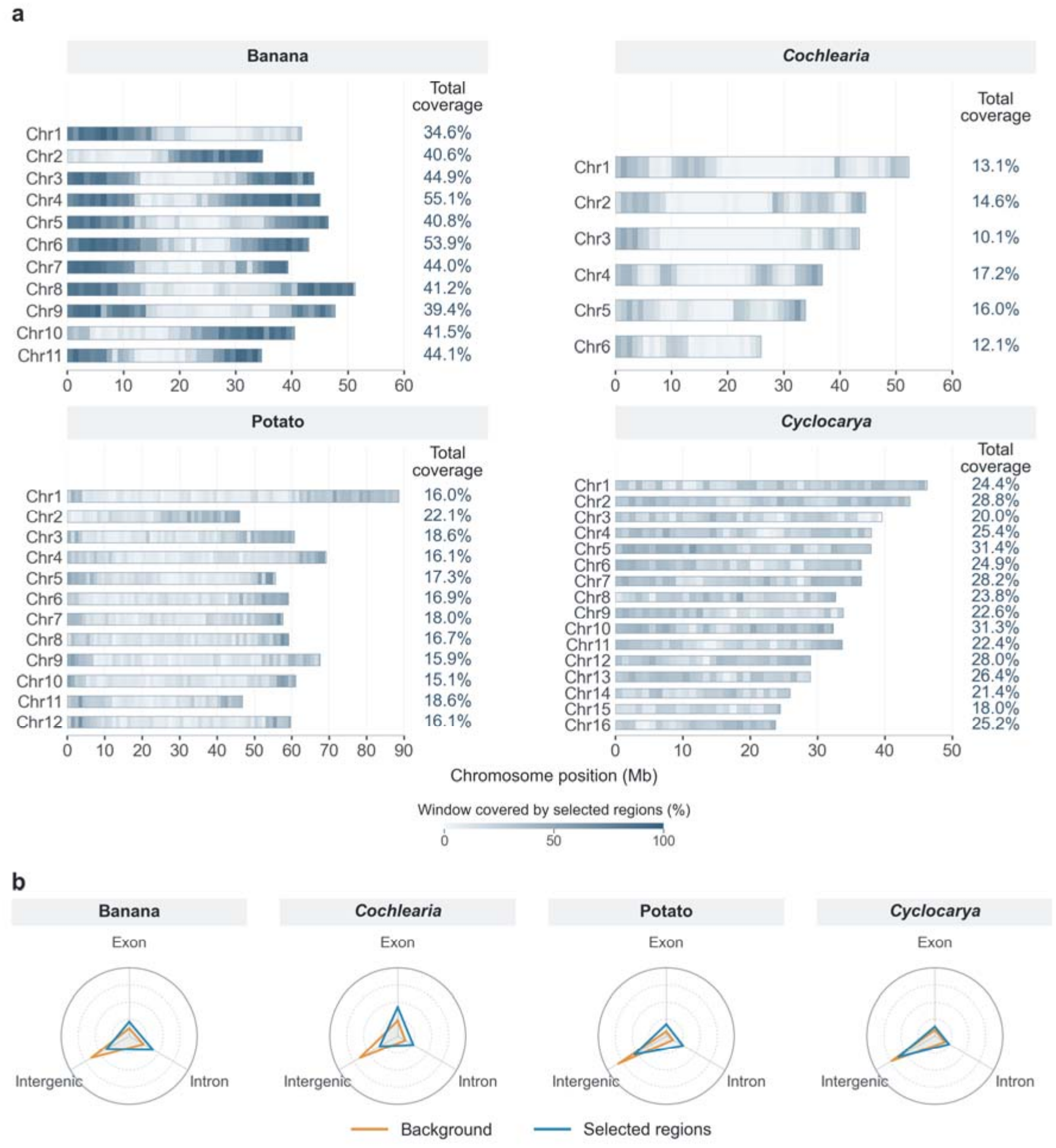
Genomic distribution and composition of high-mappability regions. a, Selected-region coverage in non-overlapping 1 Mb windows along nuclear chromosomes. Darker blue indicates a larger selected fraction of the window. Percentages to the right give the selected fraction of each chromosome. b, Exonic, intronic, and intergenic fractions in the genomic background (orange) and selected regions (blue). Concentric rings mark 25%, 50%, 75%, and 100% from the centre outwards.

Gene bodies were enriched in the selected regions of all four references (Fig. 2b). Enrichment ranged from 1.44- to 2.52-fold, with BH-adjusted q = 0.002 for each reference. However, 30.8–61.7% of the selected sequence was intergenic. High-mappability selection therefore favoured gene bodies while retaining substantial sequence outside genes.

### 3.2 Region selection improves separation of ploidy groups and classification accuracy

High-mappability regions produced allele-frequency distributions that more clearly distinguished recorded ploidy groups (Fig. 3a). Mean silhouette scores for HIGH were 0.30, 0.52, 0.62, and 0.67 in banana, *Cochlearia*, potato, and *Cyclocarya*, compared with −0.07, 0.28, 0.12, and 0.65 for LOW. The advantage persisted after matching site depths: HIGH scores ranged from 0.32 to 0.72 and exceeded those for both RANDOM and LOW within each taxon (Fig. S1; Table S5). Thus, differences in sequencing depth alone did not explain the clearer separation.

**Figure 3.**
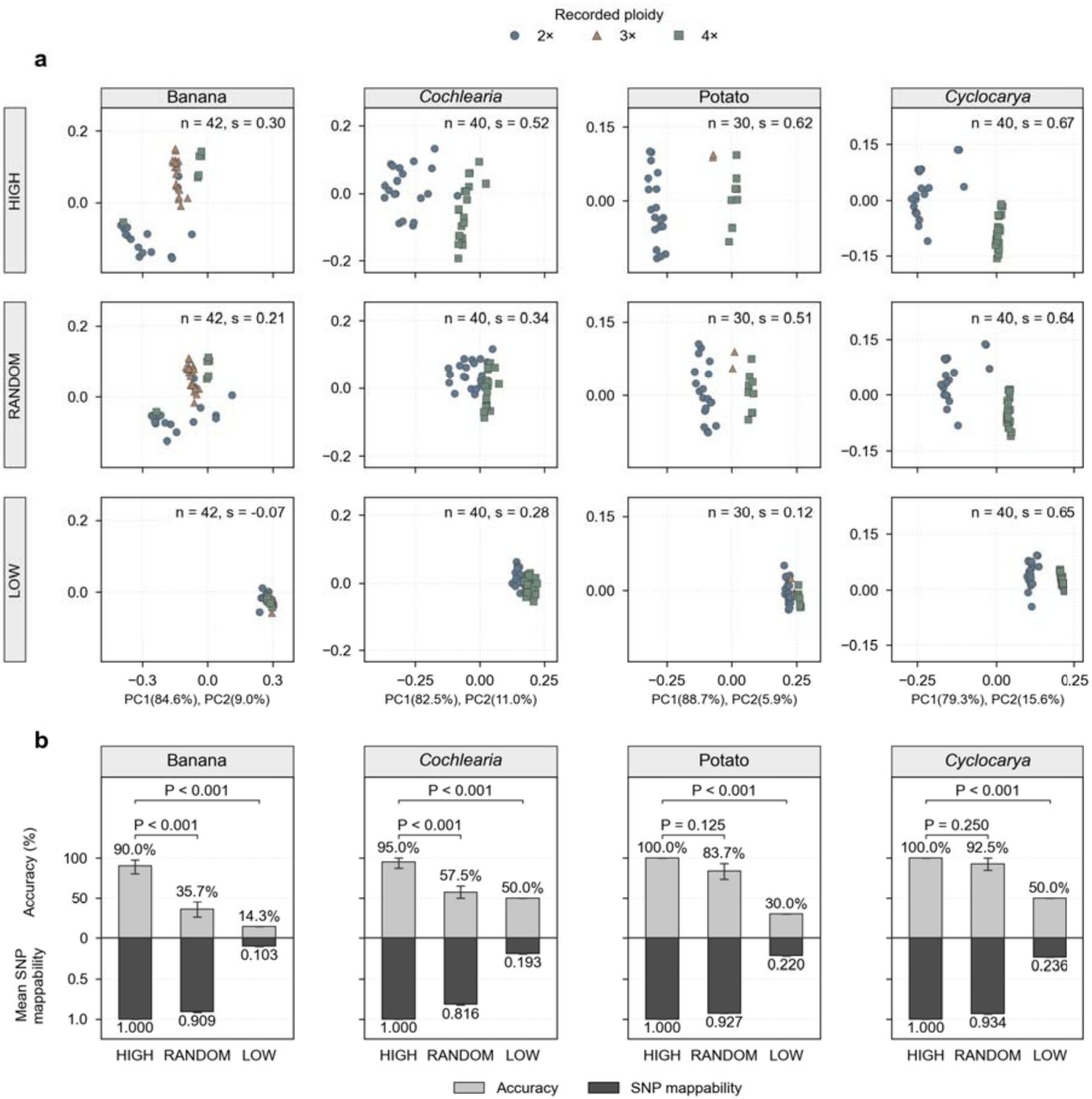
Allele-frequency distributions and classification accuracy in the region comparison. Columns show banana (n = 42), *Cochlearia* (n = 40), potato (n = 30), and *Cyclocarya* (n = 40). a, PCA plots for HIGH, RANDOM, and LOW, from top to bottom. Each point represents a sample’s mean normalised distribution over ten site draws. Circles, triangles, and squares indicate recorded diploids, triploids, and tetraploids. Region classes share a PCA basis and axis ranges within each taxon; s is the mean silhouette score in the full frequency-distribution space. b, Upward bars show accuracy averaged with equal sample weights; downward bars show mean SNP mappability. Error bars are sample-level stratified bootstrap 95% confidence intervals. Brackets indicate paired tests with Holm correction across taxa for each comparison.

The improved separation was accompanied by higher classification accuracy. HIGH achieved 90.0% accuracy in banana, 95.0% in *Cochlearia*, and 100.0% in potato and *Cyclocarya*. These values exceeded LOW by 45.0–75.7 percentage points, with Holm-adjusted P < 0.001 for every taxon (Fig. 3b; Table S4). LOW showed a marked bias towards tetraploid calls: all 1,520 runs returned 4×, including all 970 runs from diploid or triploid samples.

The advantage of HIGH over RANDOM regions varied among taxa. Accuracy increased from 35.7% to 90.0% in banana and from 57.5% to 95.0% in *Cochlearia*, representing gains of 54.3 percentage points (95% CI, 46.7–62.9) and 37.5 percentage points (95% CI, 27.5–45.0), respectively (both adjusted P values were <0.001). In potato and *Cyclocarya*, RANDOM accuracy was already 83.7% and 92.5%, and the increases to 100.0% were not significant after correction (adjusted P = 0.125 and 0.250). Mean SNP mappability in RANDOM was also relatively high in these two taxa, at 0.927 and 0.934, compared with 0.909 in banana and 0.816 in *Cochlearia*.

### 3.3 MapPloid combines higher overall accuracy with low per-sample resource use

In the complete-workflow benchmark, MapPloid correctly classified 145 of 152 samples (95.4%). Accuracy was 80.3% for nQuire native, 82.2% for nQuire prepare, 83.6% for nQuack native, and 86.8% for nQuack prepare (Fig. 4a; Table S6). MapPloid’s advantage over each comparator was significant in the overall paired analysis (Holm-adjusted P ≤ 0.015). It correctly classified 13 more samples than the best-performing comparator, nQuack prepare, which also used high-mappability regions.

MapPloid had the highest or joint-highest accuracy in each taxon: 88.1% in banana, 95.0% in *Cochlearia*, and 100.0% in potato and *Cyclocarya*. The banana estimate differs from the 90.0% Of the seven samples not correctly classified by MapPloid, six were misclassified and one was reported as UNCERTAIN (Table S6a). Both nQuack workflows correctly classified every diploid, whereas MapPloid correctly classified every triploid.

**Figure 4.**
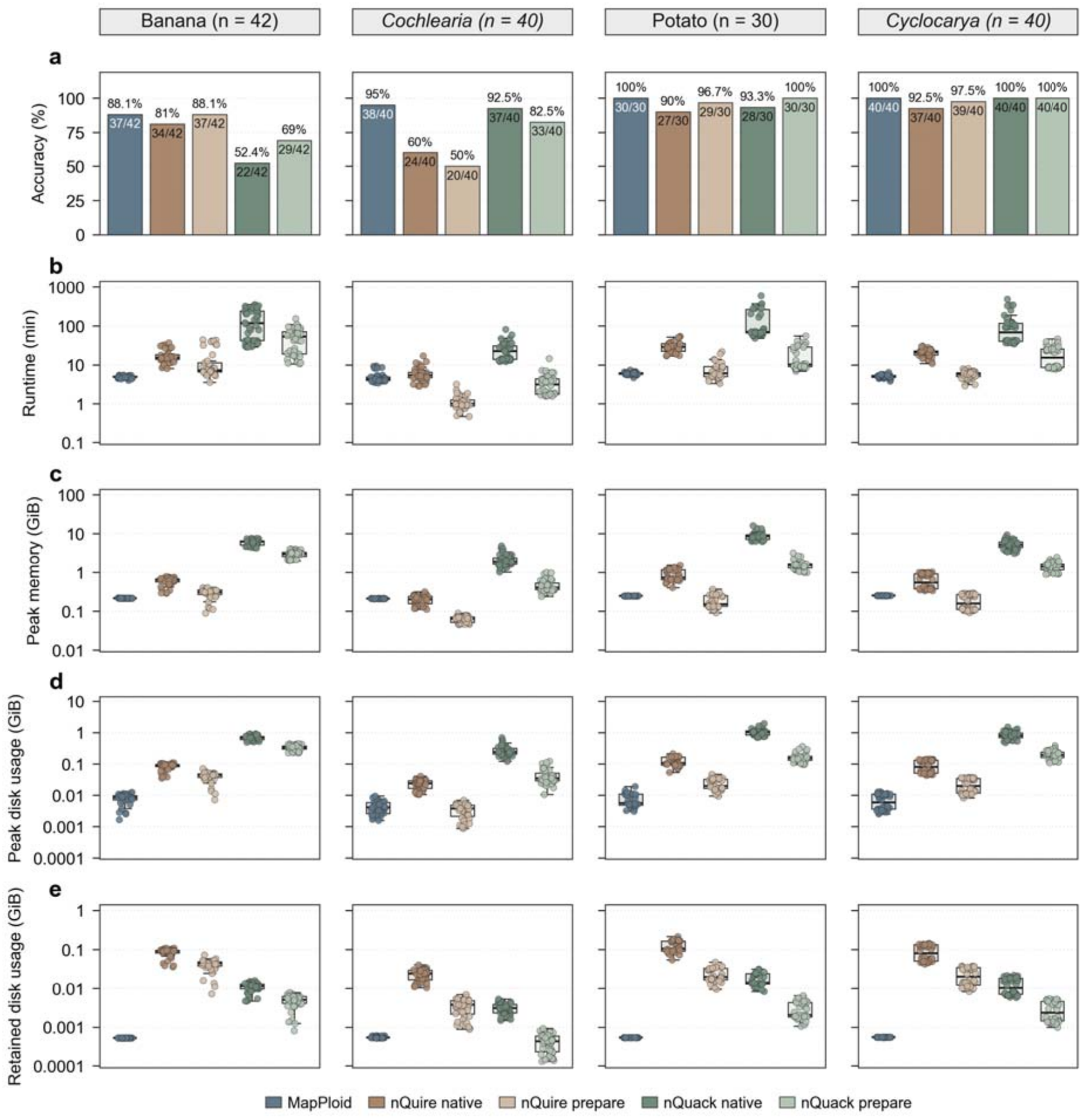
Software accuracy and computational requirements. Five workflows are compared: MapPloid, nQuire native/prepare, and nQuack native/prepare. Columns show banana, *Cochlearia*, potato, and *Cyclocarya*. The native workflows apply no additional high-mappability restriction, whereas prepare workflows are restricted to high-mappability regions. a, Accuracy, with correct/total sample counts and percentages. b–e, Runtime, peak memory, peak disk use, and retained disk use for the 152 paired samples.

Median runtime was 4.27–5.99 min per sample across taxa, shorter than both competing tools in their native workflows. Relative to MapPloid, nQuire native took 1.3–4.8 times as long and nQuack native took 5.2–23.9 times as long (Fig. 4b; Table S7). Restricting the competing tools to high-mappability regions reduced their runtimes. MapPloid remained faster in banana, potato, and *Cyclocarya*, although potato runtimes were nearly identical for MapPloid and nQuire prepare (5.99 versus 6.02 min). In *Cochlearia*, both prepare workflows were faster: 1.01 min for nQuire and 3.12 min for nQuack, compared with 4.27 min for MapPloid. Note that the MapPloid runtimes reported above do not include the MapPloid prepare step, which typically takes approximately 0.5–1 h and increases with genome size.

MapPloid also used little memory and disk space. Median peak RSS was 0.21–0.25 GiB, below both nQuack workflows in every taxon. Median peak disk use was 4.14–8.59 MiB and was lower than all four comparators in banana, potato, and *Cyclocarya*. Median retained disk use was approximately 0.54–0.56 MiB (Fig. 4c–e).

### 3.4 Ploidy inference is limited by sequencing depth but robust to k-mer length and fitted site count

The k-mer experiment revealed a trade-off between the extent of the selected regions and the evidence separating ploidy models. At 20×, all 150 runs with k = 50–150 correctly classified the three potato accessions (Fig. 5; Table S9). At k = 31, only one 11,830 bp high-mappability region remained, providing 82–133 fitted sites per run. All 30 runs were therefore UNCERTAIN. Short k-mers impose a stricter uniqueness requirement, leaving too few eligible sites for a definitive call.

**Figure 5.**
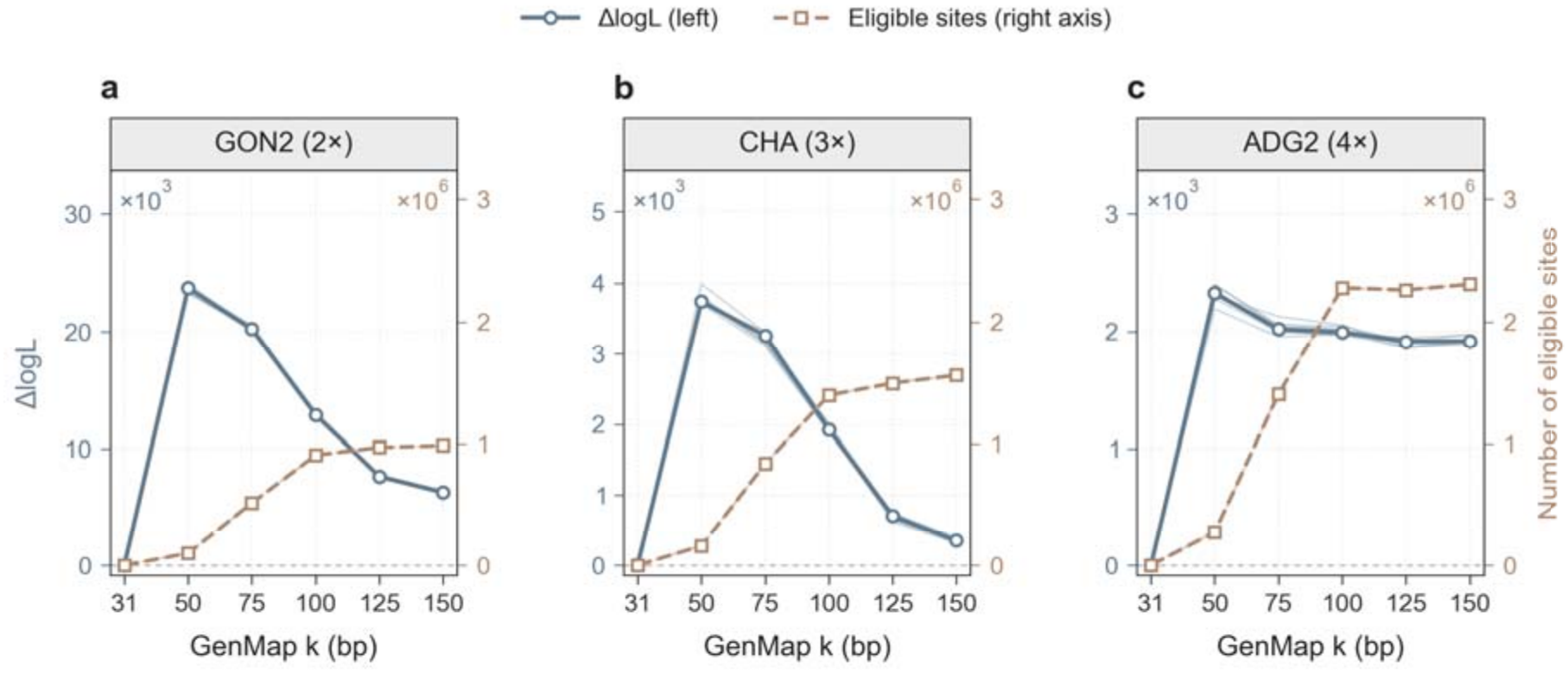
Effects of k-mer length on site availability and model support at 20× effective nuclear depth. Panels show diploid GON2, triploid CHA, and tetraploid ADG2. The x-axis gives GenMap k. Solid blue-grey lines show ΔlogL, defined as the log-likelihood of the recorded-ploidy model minus the highest log-likelihood among competing models. Dashed brown lines show the number of eligible sites. Thin lines represent ten BAM technical replicates per accession; thick lines show medians.

Within k = 50–150, the number of eligible sites generally increased with k, while ΔlogL generally decreased. For CHA, the median ΔlogL fell from 3,743.0 at k = 50 to 355.9 at k = 150. More available sites therefore did not necessarily provide stronger evidence for the recorded ploidy under the tested fitting procedure. The very small fitted site counts at k = 31 also limit direct comparison of its total ΔlogL with the other k values.

Low sequencing depth affected both site availability and discrimination between ploidies (Fig. S2; Table S8). GON2 was UNCERTAIN in all ten 5× runs because fewer than 25,000 eligible sites remained, but was correctly classified in all 40 runs at 10–30×. CHA was classified as tetraploid in all 20 runs at 5–10× and correctly as triploid in all 30 runs at 15–30×. ADG2 was correctly classified in all 50 runs at 5–30×. The three full-BAM baselines were also correct. These results identify different depth requirements for the three accessions under the tested conditions.

By contrast, changing fitted site number at fixed 20× depth and k = 100 did not change the calls. All 1,530 fits using 25,000–500,000 sites or all sites were correct (Fig. S3; Table S10). Once enough eligible sites were available in these samples, fitting more sites was not necessary to recover their recorded ploidies.

## 4 Discussion

### 4.1 Mechanisms and taxon-specific benefits of high-mappability selection

Our region comparison demonstrates that selecting high-mappability regions improves ploidy inference beyond what can be explained by sequencing coverage alone. Because clearer separation of allele-frequency distributions persisted after matching site depth, the improvement likely stems from reducing misaligned reads from repetitive or paralogous sequences that otherwise distort observed allele ratios [12].

Notably, the advantage over RANDOM regions varied substantially across taxa and could not be predicted from total repeat content alone. While *Cyclocarya* had the lowest annotated repeat content (48.1%) and correspondingly high SNP mappability in RANDOM regions (0.934), potato exhibited similarly high RANDOM SNP mappability (0.927) and baseline accuracy (83.7%) despite having the highest repeat content (66.8%). This apparent discrepancy may reflect differences in repeat age, sequence divergence, and genome structure. Short reads from divergent repeat copies can map uniquely, whereas closely similar copies offer fewer distinguishing bases [10,11]. The banana reference contains clusters of paralogous genes [23], and whole-genome duplication has shaped structural variation in *Cochlearia* [17]. Similar copies could therefore contribute to the larger gains in these two taxa, although we did not directly measure mismapping by duplication class.

### 4.2 Contributions of the statistical modelling and workflow design

Beyond region selection, MapPloid’s integrated modelling and workflow design also contribute to its performance. Even when competing tools were restricted to the same high-mappability regions, MapPloid achieved higher overall accuracy (95.4%) than both nQuack prepare (86.8%) and nQuire prepare (82.2%). By combining a truncated beta-binomial mixture model for discrete allele counts, multi-start L-BFGS-B optimization, and conservative BIC-based calling criteria, MapPloid provides a stable, unified calling framework. Meanwhile, the nested-panel strategy reduces computational cost while expanding to larger panels only when needed.

Our nQuack comparison used the normal configuration illustrated in the official tutorial. It did not include the recommended selection of filtering and modelling options using samples of known ploidy [9]. Such tuning could improve nQuack’s performance. MapPloid nevertheless offered practical advantages in these benchmarks: low per-sample memory and disk use, short runtimes, and a two-command interface.

### 4.3 Parameter choice and limits of application

Choosing k involves a balance between region stringency and site availability. In the three potato accessions, k = 31 left too few sites, whereas increasing k from 50 to 150 generally added eligible sites without increasing ΔlogL. We used k = 100 as a practical setting in this study; the experiments do not establish a universally optimal k. The appropriate choice will depend on the reference and the usable allele counts. Likewise, increasing site number cannot be assumed to compensate for low depth: all three accessions were stable across the tested site counts at 20×, but CHA required at least 15× for consistently correct calls in the depth experiment.

The present evaluation covers four plant taxa, with parameter sensitivity assessed in only three potato accessions. MapPloid requires a suitable reference genome and currently compares diploid, triploid, and tetraploid models. A dominant allele-frequency peak at 0.5 can also be compatible with both diploidy and some tetraploid inheritance patterns, limiting what allele counts alone can resolve. Broader validation is needed before extending these findings to other ploidies or genomic contexts. UNCERTAIN results and the reported diagnostics help identify samples for which additional sequencing or independent ploidy assessment is needed.

## 5 Conclusions

MapPloid improves the accuracy and efficiency of reference-based ploidy inference by combining high-mappability region selection with allele-count modelling and progressive region expansion. It correctly classified 95.4% of 152 plant samples while requiring modest per-sample computational resources. Our region and parameter experiments highlight why reliable allele counts matter: both the genomic regions sampled and sequencing depth strongly affect inference. With its simple two-command workflow, MapPloid supports efficient ploidy screening of resequenced plant samples.

## 6 Code and data availability

MapPloid is openly available at https://github.com/BioByteLab/MapPloid, and the archived release including source code, documentation, analysis data, metadata and reproducibility scripts is deposited on Zenodo (https://doi.org/10.5281/zenodo.24459118). All public resequencing data analysed in this study are available under NCBI/ENA BioProject accessions PRJNA1178355, PRJEB66308, PRJNA556263, PRJNA766763, PRJNA933976, and PRJNA356989, with sample run accessions and sources listed in Table S1. Depth summaries, region statistics, classification results, resource measurements, and sensitivity analyses are provided in Tables S2–S10, and model details and supplementary figures (Method SM1 and Figures S1–S3) are provided in the Supporting Information.

## 7 Author Contributions

P.J. implemented MapPloid and conducted the computational experiments. P.J. and Q.H. conceived and designed the study. Shuang Wang and X.W. contributed to the design of the ablation experiments and software benchmarking. Y.M. and L.X. curated and quality-controlled the sequencing data and performed part of the ploidy calling. Shiqi Wang conducted the depth-matched experiments. P.J. performed statistical analyses and visualisation. P.J. drafted and revised the manuscript. Q.H. supervised the project, provided funding support, and revised the manuscript. All authors read and approved the final manuscript.

OpenAI ChatGPT/Codex assisted with code optimisation and manuscript writing.

## 8 Funding

This work was supported by the National Natural Science Foundation of China (Grant No. 32571737) and the Fundamental Research Funds for the Central Universities.

## 9 Conflict of Interest

The authors declare no competing interests.

## Notes

https://github.com/BioByteLab/MapPloid

https://doi.org/10.5281/zenodo.24459118

### Competing Interest Statement

The authors have declared no competing interest.

