## Supplementary Material for "MapPloid: efficient ploidy inference from high-mappability genomic regions"

[*] Corresponding author: Quanjun Hu (huquanjun@scu.edu.cn). ORCID: https://orcid.org/0000-0001-6922-2144


### Method SM1. Filtering, models, and optimisation

Reference preparation. GenMap identifies high-mappability regions. After removing N bases and specified exclusions, MapPloid retains continuous segments and constructs nested analysis panels of approximately 20, 50, and 100 Mb across chromosomes and physical blocks. The `call` command starts with the smallest panel and expands to the next panel if the calling criteria are not met.

Read and site filtering. SAMtools mpileup extracts A/C/G/T counts with BAQ disabled (main-text reference [14]). Unmapped, secondary, supplementary, quality-control-failed, and duplicate-marked reads are excluded, and paired-read overlaps are handled. MAPQ and base quality must be at least 20. The two major alleles must account for at least 95% of site depth, each have a frequency of 0.15–0.85, and each be supported by at least two reads. The main experiments and sensitivity analyses used MapPloid v0.10.5 and retained sites with depth $>10$. The automatic upper-depth limit combines the 99.5th percentile of non-zero depths with median $+ 6 \times 1.4826 \times$ MAD, rounds to an integer, and includes the boundary. The sensitivity-analysis results and site counts are reported in Tables S8–S10.

Candidate models. The retained counts are fitted to diploid (M2), triploid (M3), and tetraploid (M4P) hypotheses. Let $n_i$ be the total count of the two major alleles at site $i$ and $k_i$ the count of one of those alleles.

For mean $\mu$ and overdispersion parameter $\rho$, define $\alpha = \mu(1-\rho)/\rho$ and $\beta = (1-\mu)(1-\rho)/\rho$. The beta-binomial probability is:

$$P(k|n,\mu,\rho)=\binom{n}{k}\frac{B(k+\alpha,n-k+\beta)}{B(\alpha,\beta)}$$

Here, $B$ is the beta function. At depth $n$, the allowed count set $A(n)$ is defined by $0.15 \leq k/n \leq 0.85$, $k \geq 2$, and $n-k \geq 2$. Each component is normalised over this set; superscript $T$ denotes truncation:

$$P^T(k|n,\mu,\rho)=\frac{P(k|n,\mu,\rho)}{\Sigma_{j \in A(n)} P(j|n,\mu,\rho)}$$

M2 has mean $\mu = 1/2$. M3 has means 1/3 and 2/3 with equal weights. M4P has means 1/4, 1/2, and 3/4 with weights $a/2$, $1-a$, and $a/2$, where $a$ is the combined weight of the outer peaks. A model probability is the weighted sum of its individually truncated and normalised components; weights therefore describe the mixture within the retained count range. M2 and M3 each estimate $\rho$, whereas M4P estimates $\rho$ and $a$. Parameter bounds are $10^{-5} \leq \rho \leq 0.25$ and $4/7 \leq a \leq 0.9999$. The lower bound requires support for the outer dosage components and prevents M4P from approaching the single-component M2 model as $a$ tends to zero. The upper bound retains a positive central weight.

Likelihood and model selection. Log-likelihoods are summed over fitted sites. Identical $(n, k)$ pairs can be aggregated and weighted by their frequencies without changing this sum. Models are compared using $\mathrm{BIC} = -2\log L + d\log N$, where $N$ is the number of fitted sites and $d$ is the number of free parameters: one for M2 and M3, and two for M4P.

Optimisation. The truncated mixture likelihood is maximised using L-BFGS-B from three predefined starting points. Initial $\rho$ values are $\rho = \sqrt{\rho_{min} \times \rho_{max}}$, 0.02, and 0.08. The corresponding initial $a$ values for M4P are 4/7, 0.65, and 0.90. Of the converged solutions with finite objective values, MapPloid retains the one with the highest likelihood.

Calling and diagnostics. A definitive call requires at least 25,000 eligible sites, a BIC difference of at least 10 between the second-best and best models, and convergence of all candidate models. By default, at most 100,000 sites are fitted. An unresolved result triggers expansion to the next panel; if the criteria remain unmet at 100 Mb, the final result is UNCERTAIN. Diagnostics include 100 bootstrap replicates using 5 Mb blocks, chromosome-level consistency, and goodness of fit to a theoretical allele-frequency distribution calculated from observed depths. M4P represents a tetraploid model with multiple dosage peaks; a single peak at 0.5 cannot by itself distinguish a diploid from a tetraploid with disomic inheritance.

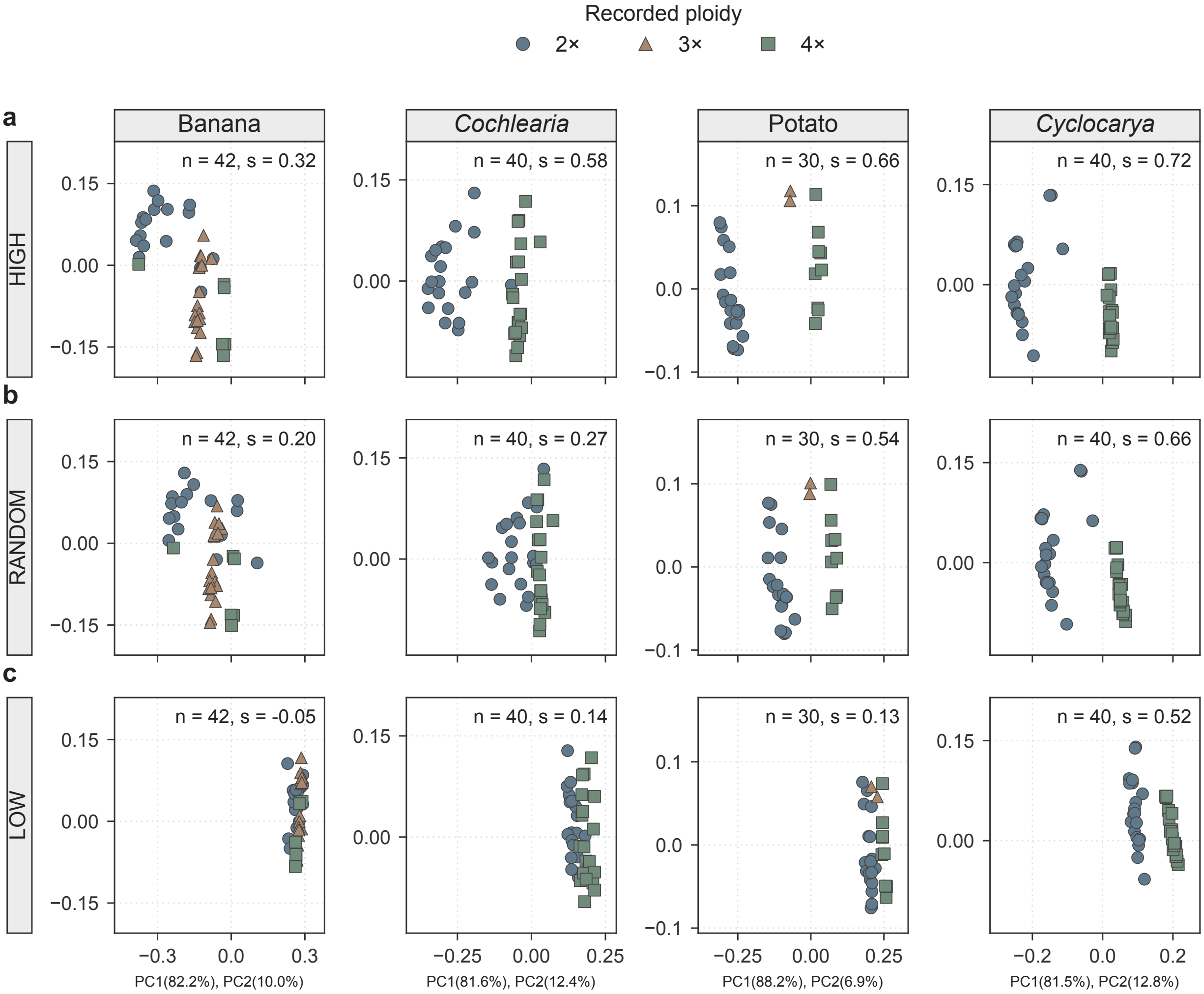



Figure S1. Allele-frequency distributions after matching site depth. Within each sample and seed, HIGH, RANDOM, and LOW use equal numbers of sites at each shared integer depth. Each point represents a sample’s mean normalised distribution. One PCA is fitted jointly to all three region classes within each taxon, with shared axis ranges; s is the mean silhouette score in the full frequency-distribution space. Columns show banana, *Cochlearia*, potato, and *Cyclocarya*; a–c show HIGH, RANDOM, and LOW, respectively.

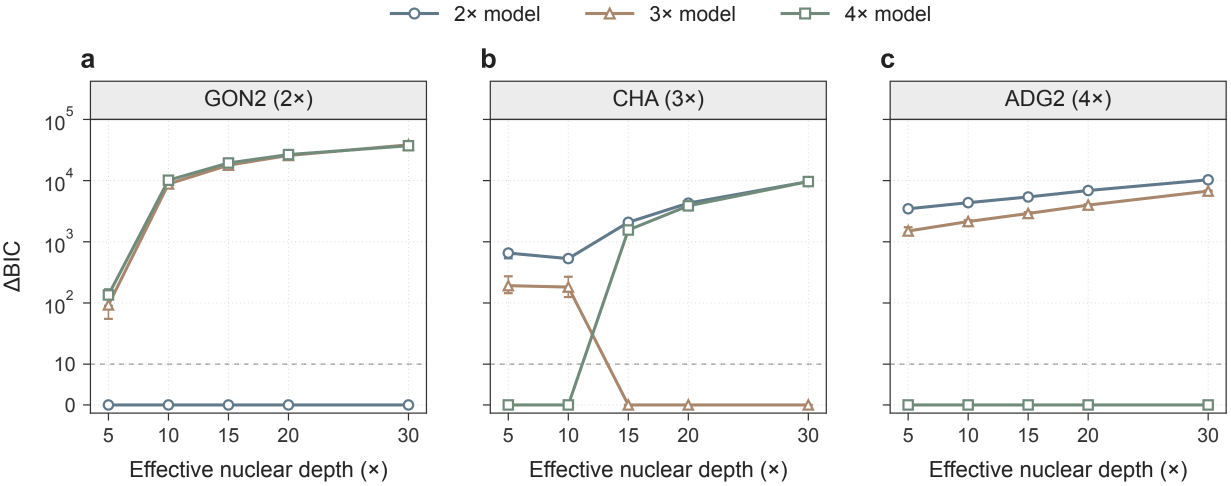


Figure S2. Effects of effective nuclear depth on model support. GON2, CHA, and ADG2 are recorded diploid, triploid, and tetraploid accessions. The x-axis shows target depth; the y-axis shows each candidate model’s BIC minus the lowest BIC in the same run. The dashed line marks $\Delta BIC = 10$. GON2 was UNCERTAIN at 5× and correctly classified at 10–30×. CHA was called 4× at 5–10× and correctly called 3× at 15–30×. ADG2 was correct at every depth tested (Table S8).

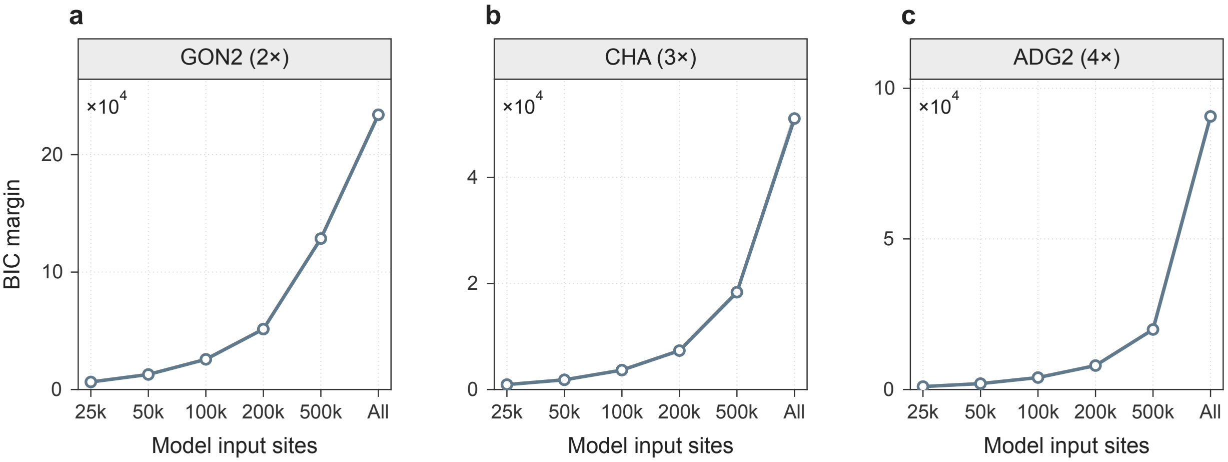


Figure S3. Effects of fitted site number on model support at 20× depth. Site counts were 25,000, 50,000, 100,000, 200,000, 500,000, and all eligible sites. The “All” category includes all eligible sites, whose number varies among BAM files. Thin lines show median BIC margins over ten site draws within each BAM; thick lines show medians across ten BAM files. The BIC margin is the BIC of the best competing model minus that of the recorded-ploidy model. All 1,530 fits were correct (Table S10).
